# A small-molecule cccDNA modulator suppresses HBV transcription in a class I histone deacetylase-dependent manner

**DOI:** 10.64898/2026.12.10.773039

**Authors:** Alfred Jiang, Mahad Sohail, Christian M. Beusch, Gavin J. Marcoe, Georgios Dangas, Evgenia Moschogianni, Jens N. Cuba, Kenneth C. Levenson, Chenhui Zou, Yichen Zhou, Adriano Aguzzi, Ype P. de Jong, David E. Gordon, Kinjal Majumder, Eleftherios Michailidis

## Abstract

Chronic hepatitis B virus (HBV) infection affects approximately 240 million individuals worldwide and remains a leading cause of infectious disease mortality. The development of curative therapies is hindered by the persistence of covalently closed circular DNA (cccDNA), which sustains viral gene expression in infected hepatocytes. The discovery of ccc_R08, an orally available small molecule reported to reduce established cccDNA, represents a promising advancement but the molecular basis of its antiviral effects remains poorly understood. To investigate this, we combined thermal proteomic profiling in HBV-infected primary hepatocytes with functional genetic screening. Of the host proteins exhibiting altered thermal solubility upon compound exposure, histone deacetylase 3 (HDAC3) emerged as a candidate of interest following arrayed CRISPR knockout screening of 50 prioritized host factors. Interestingly, across multiple HBV model systems, ccc_R08 consistently reduced viral antigen production without corresponding reductions in HBV DNA levels. Further investigation in an inducible HBV replication model revealed that ccc_R08 suppressed total 3.5-kb viral transcripts from an established pool of cccDNA without depleting the viral episome. While pharmacological inhibition of HDAC3 partially attenuated the antiviral response, genetic silencing revealed a broader dependence on class I HDACs, with simultaneous depletion of multiple family members rescuing ccc_R08’s effect. Circular chromosome conformation capture sequencing (4C-seq) further demonstrated extensive remodeling of HBV–host chromatin contacts upon drug treatment, including reduced associations with transcriptionally active genomic regions. Together, these findings demonstrate that ccc_R08 acts predominantly through a transcriptional mechanism and establish a functional link between class I HDACs and small-molecule-mediated repression of the HBV episome, opening new avenues for the therapeutic targeting of cccDNA.

## INTRODUCTION

Chronic hepatitis B virus (HBV) infection remains a major public health threat and a leading cause of infectious disease mortality worldwide, affecting an estimated 240 million individuals and accounting for approximately 1.1 million deaths in 2024, primarily due to liver cirrhosis and hepatocellular carcinoma.^1^ Nucleos(t)ide analogues (NAs), the current standard for HBV treatment, effectively suppress viral replication but rarely achieve a functional cure, defined as sustained loss of hepatitis B surface antigen (HBsAg) and serum HBV DNA following cessation of therapy.^2–4^ The recent approval of the antisense oligonucleotide bepirovirsen in the United States represents a significant step toward this goal. By targeting HBV transcripts, bepirovirsen achieved functional cure in approximately 20% of treated patients on NA therapy in two phase III clinical trials.^5^ Nevertheless, the development of therapeutic strategies capable of achieving durable functional cure across a broader patient population remains a major global health priority.

Covalently closed circular DNA (cccDNA), the highly stable nuclear form of the viral genome that serves as the template for all viral RNAs required for productive replication, drives HBV persistence. ^6, 7^ Unlike the replicative intermediates targeted by NAs, cccDNA persists within infected hepatocytes and can be replenished through intracellular recycling of newly synthesized relaxed circular DNA (rcDNA) or infection of new hepatocytes.^2, 8^ Although estimates of cccDNA turnover vary, recent mathematical modeling of clinical data estimated a median cccDNA half-life of approximately 7.7 years in patients receiving NA therapy.^9^ Furthermore, HBV DNA integrated into the host genome can substantially contribute to persistent HBsAg production, particularly after prolonged antiviral treatment.^10^ These findings underscore the importance of therapeutic strategies that can eliminate or durably silence the cccDNA reservoir.

Several approaches to targeting cccDNA are currently under investigation, including preventing its formation and replenishment, promoting its degradation, and establishing durable transcriptional repression. Entry inhibitors and capsid assembly modulators can restrict pathways that contribute to cccDNA replenishment, whereas emerging gene-editing technologies such as the clinical-stage candidate PBGENE-HBV aim to directly eliminate cccDNA and inactivate integrated HBV DNA.^8, 11–13^ Alternatively, some strategies exploit the host machinery involved in the epigenetic regulation of cccDNA. For example, interferon-α has been shown to inhibit HBV transcription by inducing cccDNA-associated histone hypoacetylation and promoting the recruitment of transcriptional corepressors.^14^ More recently, programmable epigenetic silencers such as CRMA-1001 and TUNE-401 have demonstrated sustained suppression of HBV gene expression through targeted methylation of viral DNA.^15, 16^ Together, these findings highlight the therapeutic potential of modulating the transcriptional state of cccDNA to achieve sustained suppression of viral gene expression without eliminating the viral episome.

The discovery of a small molecule that can eliminate established cccDNA has long been a major goal in HBV drug development. Early phenotypic screens identified the disubstituted sulfonamides CCC-0975 and CCC-0346, which primarily inhibit cccDNA formation from viral DNA precursors.^17^ Subsequent screening of natural products identified three hydrolyzable tannins—punicalagin, punicalin, and geraniin—that similarly impaired cccDNA establishment.

Notably, punicalagin and punicalin also modestly accelerated the decay of preexisting cccDNA, providing early evidence that small molecules could influence the stability of established viral episomes.^18^ More recent medicinal chemistry efforts have identified xanthone-derived compounds capable of reducing cccDNA abundance.^19^ A particularly promising advancement in this area was the discovery of ccc_R08, a first-in-class orally available flavonoid derivative identified by Roche through a phenotypic screen of over 846,000 compounds in HBV-infected primary human hepatocytes (PHHs).^20^ Unlike many previously identified cccDNA modulators that primarily interfere with cccDNA formation, ccc_R08 was reported to reduce the abundance of established cccDNA, accompanied by reductions in viral transcripts, antigens, and replicative intermediates. Importantly, studies of ccc_R08 in the HBVcircle mouse model resulted in sustained suppression of viral markers following treatment withdrawal, with intrahepatic levels of surrogate cccDNA reduced to below the limit of quantification at the end of follow-up.^20, 21^ Despite its therapeutic promise, ccc_R08 requires further optimization to improve its potency and safety. Initial transcriptional profiling and chemical rescue screens have implicated several host regulatory pathways in its antiviral activity, but its molecular target and precise mechanism of action remain unresolved.^20^ Elucidating the host factors and mechanisms underlying ccc_R08’s activity will not only inform the development of more potent and selective analogues but also uncover novel therapeutic insights for targeting cccDNA.

Here, we report a combined proteomic, genetic, and pharmacological approach to identify host factors involved in ccc_R08’s antiviral activity and characterize its effects on the viral episome. Interactome profiling of ccc_R08 in mouse-passaged primary human hepatocytes (mpPHHs)^22^ followed by functional characterization of candidate host factors identified class I histone deacetylases (HDACs) as key determinants of ccc_R08-mediated suppression of viral gene expression. Notably, this suppression occurred without a corresponding reduction in HBV DNA species and was accompanied by substantial alterations in the HBV–host chromatin landscape. Collectively, our findings provide new insights into the mechanism of action of ccc_R08 and highlight the importance of host chromatin regulatory machinery in the suppression of cccDNA transcription.

## RESULTS

### Proteome Integral Solubility Alteration identified candidate ccc_R08-responsive proteins in both *in vivo* and *in vitro* HBV-infected mouse-passaged primary human hepatocytes

To identify host factors potentially involved in ccc_R08’s antiviral activity, we performed Proteome Integral Solubility Alteration (PISA), a thermal proteomics approach that measures compound-induced changes in protein thermal solubility in living cells.^23^ These changes may reflect either direct compound binding or indirect perturbations of protein complexes and cellular pathways.^23–25^ We first applied PISA to *in vivo* genotype A HBV-infected mouse-passaged primary human hepatocytes (HBV-mpPHHs). In this physiologically relevant model system, we harvest hepatocytes from highly humanized liver chimeric mice when viremia plateaus (∼8 weeks after infection), and almost all human hepatocytes are infected.^22, 26–28^ Following isolation and validation of infection in culture, HBV-mpPHHs were treated with 5 or 50 µM ccc_R08 or DMSO vehicle control for 1 h, followed by PISA processing (**Figure 1A, S1A**).

**Figure 1.**
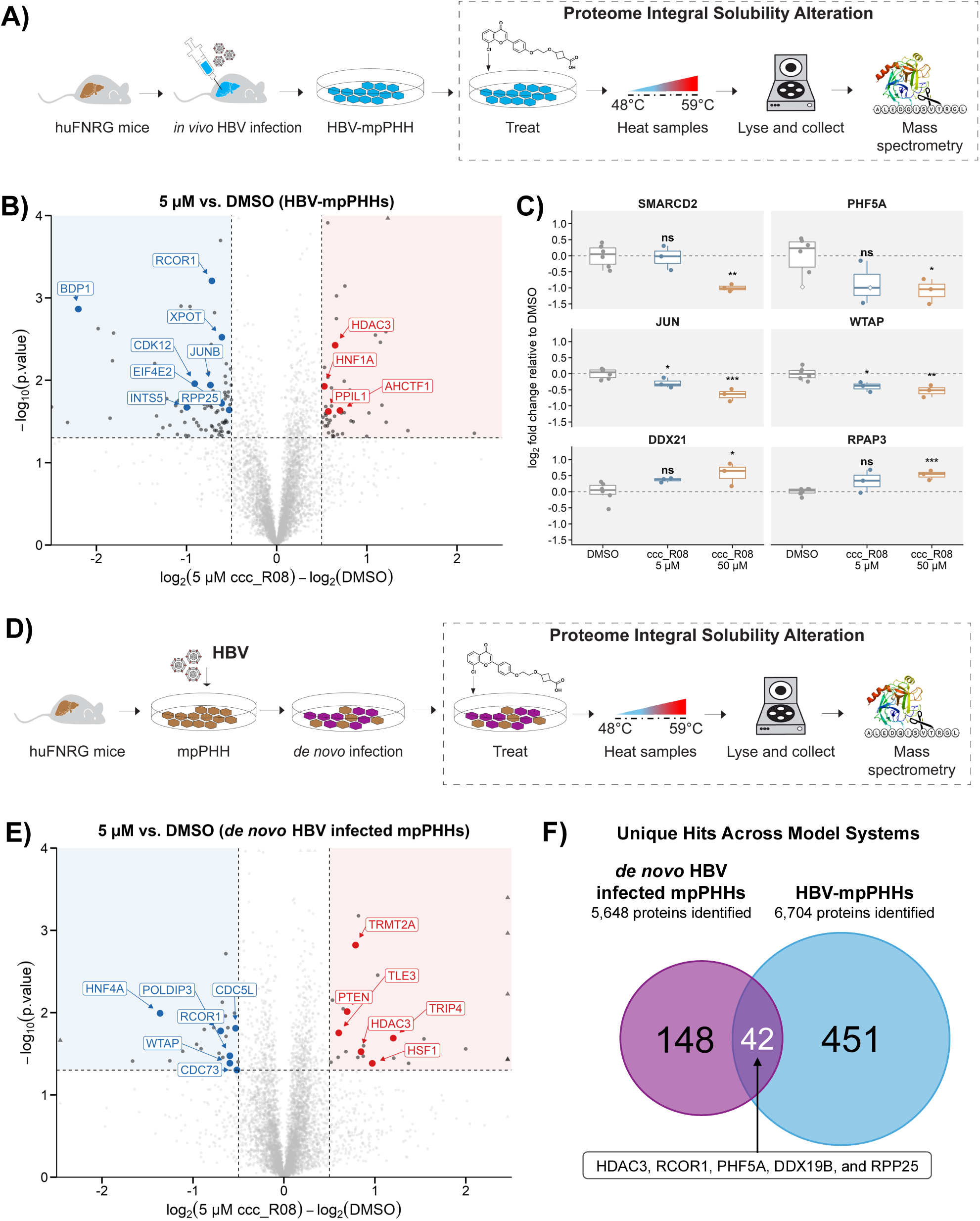
PISA reveals ccc_R08’s interactome in two different mpPHH infection systems. (**A**) Graphical illustration of PISA performed on HBV-mpPHHs treated with either 5 or 50 µM of ccc_R08. Two independent experiments were performed with at least 3 technical replicates for each treatment condition. (**B)** Representative volcano plot from one screen showing proteins with increased (red quadrant) or decreased (blue quadrant) thermal solubility following 1 h of treatment with 5 µM ccc_R08. Selected significant host factors involved in nuclear processes, chromatin regulation, and transcription are highlighted in red based on their potential relevance to HBV gene expression. Significance was defined as p < 0.05 and |log₂FC| > 0.5. (**C)** Boxplots illustrating concentration-associated changes in thermal solubility of selected nuclear and transcription-related host factors in ccc_R08-treated HBV-mpPHHs from one screen. Individual points represent technical replicates (DMSO, n = 6; each ccc_R08 concentration, n = 3). Statistical significance relative to DMSO was assessed using two-sided, unpaired Student’s t-tests. Statistical significance was defined as an unadjusted p < 0.05 (* p < 0.05, ** p < 0.01, *** p <0.001, ns p ≥ 0.05). (**D)** Graphical illustration of PISA performed on *de novo* HBV-infected mpPHHs treated with either 5 or 50 µM of ccc_R08. One experiment was performed with 3 technical replicates for each treatment condition. (**E)** PISA volcano plot of *de novo* HBV-infected mpPHHs treated with 5 µM ccc_R08 for 1 h. Selected significant host factors involved in nuclear processes are highlighted in red. (**F)** Venn diagram illustrating the total number of unique proteins identified, significant hits, and overlapping significant hits across HBV-mpPHH and *de novo* HBV infected mpPHH screens.

Across two independent biological experiments, 493 unique host proteins exhibited significant changes in thermal solubility (|log₂FC| > 0.5, p < 0.05) in at least one ccc_R08 treatment condition (**Figure S1B, S1C**). Pathway analysis revealed a diverse set of responsive proteins spanning multiple cellular processes, including membrane transport, lipid metabolism, chromatin regulation, and transcription (**Figure S1D**). Given the potential relevance of nuclear and transcription-related host factors to HBV gene expression regulation, we prioritized these proteins for further investigation. At 5 µM ccc_R08, several such factors exhibited altered thermal solubility, including RCOR1, CDK12, JUNB, and histone deacetylase 3 (HDAC3), a chromatin modifier previously implicated in HBV transcriptional regulation (**Figure 1B**).^29, 30^ Notably, several candidates also showed more pronounced solubility changes following treatment with 50 µM ccc_R08, including SMARCD2, WTAP, DDX21, RPAP3, and JUN, a transcription factor involved in HBV-related liver tumorigenesis (**Figure 1C**).^31^

To determine whether ccc_R08-induced proteomic alterations were conserved across distinct HBV infection systems, we extended our PISA analysis to *de novo* HBV-infected mpPHHs. These cells were harvested from humanized liver chimeric mice and infected with genotype D HBV in culture. At 12 days post-infection, following confirmation of HBV replication, cells were treated with 5 or 50 µM ccc_R08 or DMSO vehicle control for 1 h (**Figures 1D and S2A**). At 5 µM, we identified notable nuclear factors not seen in the HBV-mpPHHs screen, such as HNF4a, an essential host factor that directly binds to and activates the HBV core promoter.^32,33^ Comparison of the two infection systems revealed 42 shared ccc_R08-responsive host factors, including HDAC3, RCOR1, PHF5A, DDX19B, and RPP25 (**Figures 1F and S2C**). Importantly, HDAC3 exhibited increased thermal solubility following treatment with 5 µM ccc_R08 in both infection models (**Figures 1B and 1E**). Collectively, these findings identified a subset of ccc_R08-responsive host factors conserved across distinct HBV infection systems and provided a basis for subsequent functional interrogation.

### Validation of PISA hits using arrayed CRISPR knockout screens identified HDAC3 as a potential host determinant of ccc_R08’s antiviral response

To further investigate the 641 unique host factors identified across our PISA screens, we first established a prioritization strategy that incorporated cross-system consistency, concentration-associated solubility changes, technical feasibility, and biological relevance to HBV infection. Based on these criteria and a literature review,^20, 30, 34–37^ we selected 50 host factors for functional screening (**Figure 2A**).

**Figure 2.**
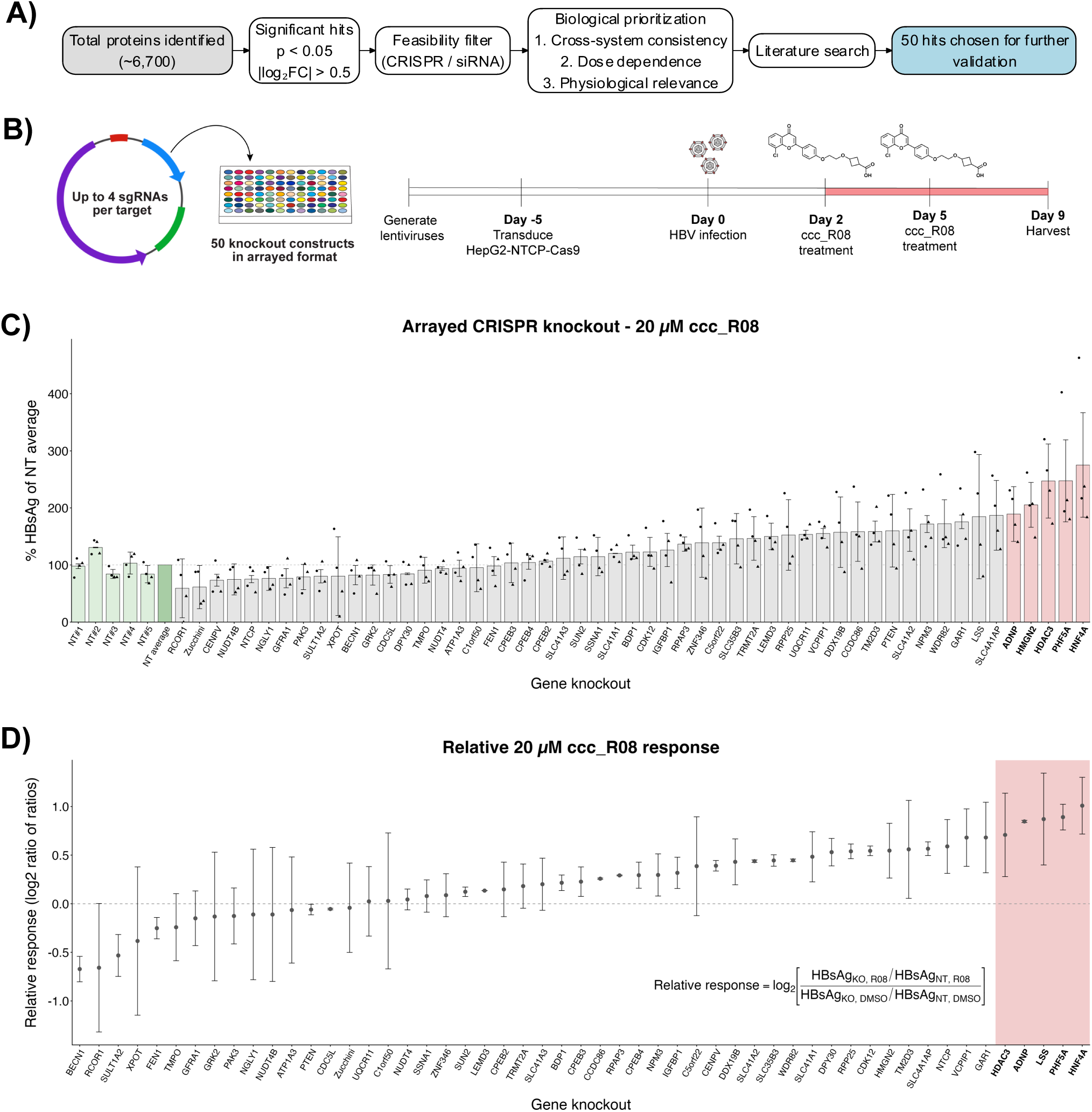
Arrayed CRISPR screening of PISA hits identifies HDAC3, ADNP, and PHF5A as candidate host determinants of ccc_R08 antiviral activity. **(A)** Workflow for selecting 50 PISA-derived candidates for functional validation. **(B)** Experimental design of the arrayed CRISPR knockout (KO) screen. HepG2-NTCP-Cas9 cells were transduced with gene-specific lentiviral constructs encoding up to four distinct sgRNAs per target gene and infected with HBV five days later. Cells were treated with DMSO or ccc_R08 on days 2 and 5 post-infection, and supernatants were collected on day 9. **(C)** Secreted HBsAg levels of each gene knockout following 20 µM ccc_R08 treatment. Values are normalized to the average of treatment-matched non-targeting (NT) controls (highlighted in green) and expressed as percentages. The five candidates exhibiting the largest increase in HBsAg relative to NT controls are highlighted in red. **(D)** Relative ccc_R08 responses calculated as the log₂ ratio of R08/DMSO HBsAg fold changes in each KO relative to NT controls. Positive values indicate attenuation of ccc_R08 activity, whereas negative values indicate enhanced R08 responsiveness. The five candidates exhibiting the largest changes in relative drug response (accounting for baseline changes in viral replication following gene knockout) are highlighted in red. Data represent the mean from two independent biological screens (n = 2), with individual replicate points ± SD shown in (C) and average values ± SEM shown in (D).

Plasmid constructs targeting candidate host factors were obtained from a previously established whole-genome human gene ablation library, which include up to four distinct sgRNAs per gene.^38^ Lentiviruses were generated from these constructs in an arrayed format and used to transduce HepG2-NTCP-Cas9 cells in 96-well plates. Five days after transduction, cells were infected with HBV. To allow for initial cccDNA establishment, cells received 5 or 20 µM ccc_R08 on day 2 post-infection, followed by a second treatment on day 5. Culture supernatants were collected and cells were fixed on day 9 post-infection (**Figure 2B**). Two independent biological screens were performed, with non-targeting controls reaching HBV infection rates of approximately 35-40% as assessed by immunofluorescence core antigen staining (**Figure S3A**).

To identify host factors that may contribute to ccc_R08 antiviral activity, we first compared secreted HBsAg levels in cells targeted for individual gene knockouts with those of treatment-matched non-targeting (NT) controls. Under 20 µM ccc_R08 treatment, cells targeted for knockout of ADNP, HMGN2, HDAC3, PHF5A, and HNF4A exhibited the greatest increases in HBsAg secretion relative to NT controls (**Figure 2C**). Because genetic perturbation of individual host factors may independently influence HBV antigen production, we subsequently accounted for baseline differences in HBsAg secretion by calculating, for each targeted gene, the log₂ ratio of normalized HBsAg levels in ccc_R08-treated cells to those in DMSO-treated cells. This analysis identified HDAC3, ADNP, LSS, PHF5A, and HNF4A as the five candidates exhibiting the greatest apparent attenuation of ccc_R08 responsiveness (**Figure 2D**). Notably, HDAC3, ADNP, PHF5A, and HNF4A ranked among the top five candidates in both analyses.

Among these candidates, HDAC3 was of particular interest because PISA identified it in both mpPHH systems, has an established role in the epigenetic regulation of HBV transcription, and was previously implicated in ccc_R08 antiviral activity through a targeted chemical rescue screen.^20^ Together, these observations provided a rationale for investigating HDAC3’s contribution to ccc_R08’s antiviral activity.

### Pharmacological inhibition of HDAC3 attenuated the antiviral activity of ccc_R08

Our initial characterization of ccc_R08 in *de novo* HBV-infected HepG2-NTCP cells, *de novo* HBV-infected mpPHHs, and HBV-mpPHHs consistently revealed reductions in viral antigen levels without corresponding reductions in HBV DNA species, suggesting that ccc_R08 may exert its antiviral activity through a transcriptional mechanism (**Figure S4A-C**). To further characterize this phenotype, we employed HepDE19 cells, an inducible HBV replication model developed to identify small-molecule modulators of cccDNA.^17^ HepDE19 cells harbor an integrated genotype D HBV genome under the control of a tetracycline-responsive promoter, allowing for inducible viral transcription and subsequent intracellular accumulation of cccDNA upon withdrawal of tetracycline or doxycycline. Importantly, the precore start codon within the integrated HBV genome is disrupted and restored only after cccDNA formation, making HBeAg expression dependent on cccDNA-derived transcripts.^8, 17^ To evaluate ccc_R08 activity against an established pool of cccDNA, HepDE19 cells were cultured in the absence of doxycycline for 13 days, followed by reintroduction of doxycycline to suppress transcription from the integrated HBV genome and limit further cccDNA replenishment (**Figure 3A**). Cells were subsequently treated with ccc_R08 (20 µM) on days 0 and 2 and harvested on day 5 for viral antigen, DNA, and RNA analyses. Consistent with our observations in HBV infection models, ccc_R08 significantly reduced HBeAg secretion (**Figure 3B**), without a corresponding reduction in extracellular HBV DNA, total intracellular HBV DNA, or cccDNA, the latter quantified using cccDNA inversion quantitative PCR (cinqPCR) (**Figure 3C**).^39^ Notably, ccc_R08 treatment resulted in an approximately 60% reduction in total 3.5-kb HBV RNA levels (**Figure 3D**).

**Figure 3.**
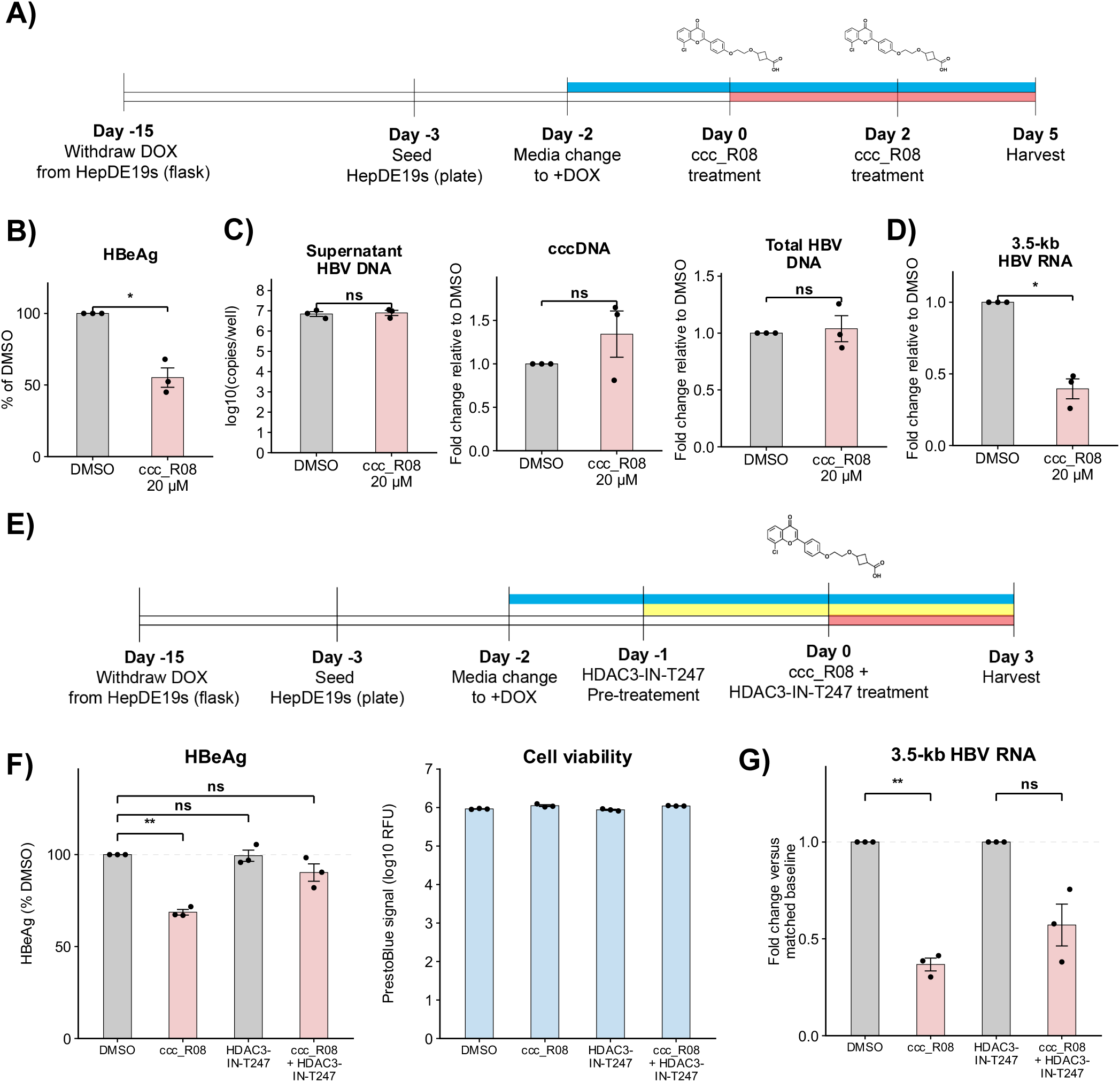
Pharmacological inhibition of HDAC3 partially attenuates ccc_R08-mediated suppression of HBV transcription and HBeAg. **(A)** Experimental workflow for evaluating ccc_R08 activity against an established pool of cccDNA in HepDE19 cells using doxycycline cycling. **(B–D)** Effects of ccc_R08 (20 µM) on HBeAg secretion, HBV DNA species, and total 3.5-kb HBV transcripts. Data are presented as mean ± SEM from three independent biological experiments, with three technical replicates per condition in each experiment. Differences between DMSO- and ccc_R08-treated groups were assessed using two-sided one sample t-tests on experiment-level measurements. For qPCR-derived measurements, normalized fold-change values were log2-transformed prior to statistical analysis. Intracellular total HBV DNA and cccDNA levels were normalized to RNase P, while total 3.5-kb HBV RNA levels were normalized to TBP mRNA. **(E)** Experimental workflow for evaluating the effects of ccc_R08 (20 µM) in combination with the HDAC3 inhibitor HDAC3-IN-T247 (1 µM) in HepDE19 cells using doxycycline cycling. **(F)** HBeAg levels in each treatment group were compared with DMSO control using two-sided one sample t-tests across three independent experiments. PrestoBlue fluorescence was summarized as mean ± SEM across three measurements per condition from one experiment. **(G)** Total 3.5-kb HBV RNA in HepDE19 cells treated with ccc_R08 with or without HDAC3-IN-T247 was measured by qRT-PCR, normalized to TBP mRNA, and expressed as fold change relative to the matched control (DMSO for ccc_R08 alone and HDAC3-IN-T247 alone for the combination). Log2-transformed fold changes were compared with matched controls using two-sided one sample t-tests across three independent experiments. **(F–G)** Unless stated otherwise, data are presented as mean ± SEM from three independent biological experiments. Statistical significance was defined as an unadjusted p < 0.05 (* p < 0.05, ** p < 0.01, ns p ≥ 0.05).

Collectively, these findings suggested that ccc_R08 suppresses viral gene expression from an established pool of cccDNA rather than reducing cccDNA abundance under these experimental conditions.

Given the potential involvement of HDAC3 in ccc_R08 activity, we next investigated whether pharmacological inhibition of HDAC3 could attenuate its antiviral effects using HDAC3-IN-T247, a potent and selective small-molecule inhibitor of HDAC3.^40^ Following a similar doxycycline-cycling approach, HepDE19 cells were pretreated with HDAC3-IN-T247 (1 µM) for 24 h prior to ccc_R08 treatment and maintained in the presence of the inhibitor throughout the treatment period (**Figure 3E**). After three days of treatment, ccc_R08 significantly suppressed HBeAg secretion, whereas this effect was moderately reduced in the presence of HDAC3-IN-T247 (**Figure 3F**). No appreciable differences in cell viability were observed across treatment groups (**Figure 3F**). Since HDAC3 inhibition alone altered baseline levels of 3.5-kb HBV RNA, the effects of ccc_R08 on viral RNA levels were evaluated relative to their respective inhibitor-matched controls. Under these conditions, ccc_R08 reduced 3.5-kb HBV RNA levels by approximately 63% in the absence of HDAC3 inhibition, compared with approximately 43% in the presence of HDAC3-IN-T247 (**Figure 3G**). Together, these findings support a functional role for HDAC3 in mediating ccc_R08’s antiviral activity.

### Knockdown of class I histone deacetylases rescued ccc_R08’s transcriptional effect

To further investigate the contribution of HDAC3 to the antiviral activity of ccc_R08 using an orthogonal genetic approach, we performed two sequential siRNA transfections in HepDE19 cells subjected to doxycycline cycling, as previously described, before treatment with ccc_R08 (20 µM) (**Figure 4A**). Interestingly, despite confirmation of HDAC3 knockdown by qRT-PCR and western blot, HDAC3 silencing alone did not attenuate ccc_R08-mediated suppression of HBeAg, total 3.5-kb HBV RNA, or precore-specific transcripts (**Figure S5A-C**). HDAC3 is one of four members of the class I histone deacetylase family, several of which exhibit overlapping target specificities and regulatory functions. Previous studies have demonstrated that HDAC1, HDAC2, and HDAC3 have partially redundant functions in regulating histone modifications, cellular signaling, and transcription, with simultaneous depletion of these enzymes eliciting more pronounced phenotypes than depletion of individual isoforms.^41–43^ We therefore hypothesized that functional redundancy among class I HDACs may limit the extent to which silencing HDAC3 alone attenuates the antiviral activity of ccc_R08. To investigate this possibility, we individually silenced HDAC1, HDAC2, and HDAC3, and simultaneously silenced HDAC1/2/3 or all four class I HDACs (HDAC1/2/3/8).

**Figure 4.**
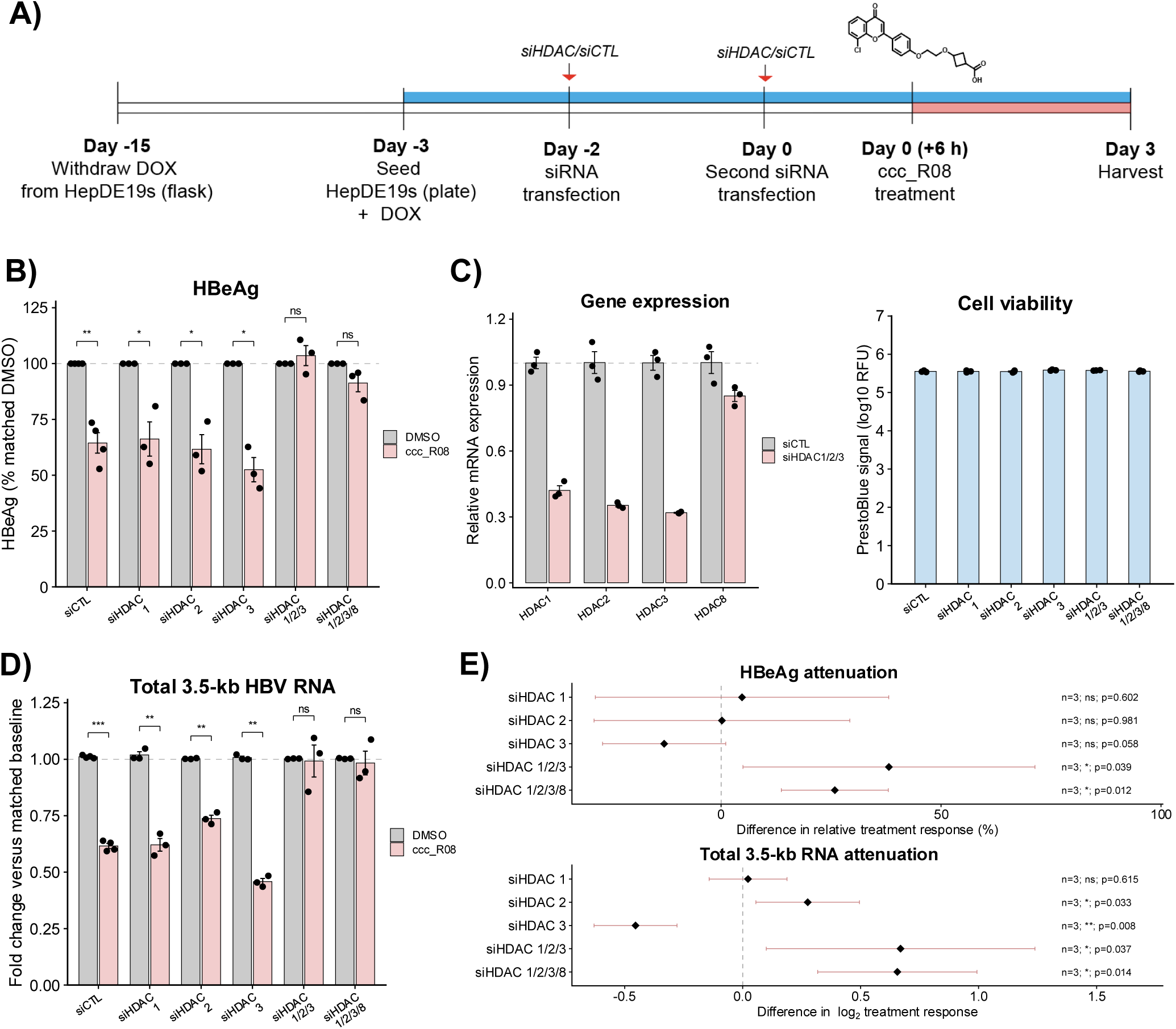
Class I HDAC silencing rescues ccc_R08-mediated suppression of HBV transcription and HBeAg secretion in HepDE19 cells. **(A)** Experimental workflow for evaluating the effects of class I HDAC silencing on ccc_R08 activity against an established pool of cccDNA in HepDE19 cells using doxycycline cycling and two sequential siRNA transfections. **(B)** Effects of class I HDAC silencing on ccc_R08-mediated suppression of HBeAg. Values are expressed as percentages relative to the respective siRNA-matched DMSO controls. **(C)** Relative mRNA expression of HDAC1, HDAC2, HDAC3, and HDAC8 in HepDE19 cells transfected with siRNAs targeting HDAC1/2/3 compared with nontargeting control siRNA. Expression was normalized to TBP mRNA and reported as fold change relative to cells transfected with nontargeting control siRNA. Cell viability was assessed using PrestoBlue in HepDE19 cells transfected with control siRNA, siHDAC1, siHDAC2, siHDAC3, siHDAC1/2/3, or siHDAC1/2/3/8. Data are presented as three technical replicates from one biological replicate experiment. **(D)** Effects of class I HDAC silencing on ccc_R08-mediated suppression of HBV transcription, assessed by quantification of total 3.5-kb HBV RNA following treatment with ccc_R08 (20 µM). **(B, D)** Data are presented as mean ± SEM from independent biological experiments (n = 4 for siCTL and n = 3 for all HDAC knockdown conditions). The effects of ccc_R08 treatment and siRNA-mediated HDAC silencing were evaluated using two-sided one-sample t-tests of within-experiment effects against zero, with the interaction between treatment and silencing condition used to assess attenuation of ccc_R08 activity. For the 3.5-kb HBV RNA measurements, fold changes relative to the matched DMSO control for each siRNA group were log₂-transformed before statistical analysis. Statistical significance was defined as an unadjusted p < 0.05 (* p < 0.05, ** p < 0.01, *** p <0.001, ns p ≥ 0.05). **(E)** Attenuation was quantified as the difference in treatment response between each HDAC knockdown and siCTL within each independent experiment, with positive values indicating reduced compound-mediated suppression. Diamonds show mean interaction effects and error bars indicate 95% confidence intervals; n denotes independent experiments, and p-values are from two-sided, unadjusted t-tests against zero.

Consistent with previous studies implicating class I HDACs in the regulation of HBV transcription, silencing these enzymes altered basal levels of viral antigen and RNA expression (**Figure S6A and S6B**).^30, 44, 45^ To account for these differences, treatment responses were normalized to their respective siRNA-matched vehicle controls. Whereas silencing individual HDAC isoforms did not attenuate ccc_R08-mediated suppression of HBeAg, simultaneous silencing of HDAC1/2/3 or HDAC1/2/3/8 largely abrogated this effect (**Figure 4B**). Efficient knockdown of HDAC1, HDAC2, and HDAC3 in the combined knockdown condition was confirmed by qRT-PCR, with no appreciable changes in cell viability observed following siRNA-mediated silencing (**Figure 4C**). A similar phenotype was observed at the transcriptional level, whereby simultaneous silencing of multiple class I HDACs markedly attenuated ccc_R08-mediated suppression of total 3.5-kb HBV RNA (**Figure 4D**). Interaction analyses confirmed that simultaneous silencing of HDAC1/2/3 or HDAC1/2/3/8 significantly attenuated the antiviral activity of ccc_R08 at both the antigen and transcript levels, whereas silencing of individual isoforms resulted in weaker or no attenuation (**Figure 4E**). Interestingly, HDAC2 silencing partially attenuated ccc_R08-mediated suppression of total 3.5-kb HBV RNA, whereas HDAC3 silencing moderately enhanced this effect.

Collectively, these findings support the functional dependence of ccc_R08-mediated suppression of HBV gene expression on class I HDACs and are consistent with the functional redundancy among individual HDAC isoforms.

### ccc_R08 reshapes HBV-host chromatin contacts

The spatial organization of HBV cccDNA within the host nucleus has been implicated in regulating viral transcription, with transcriptionally active and inactive cccDNA preferentially associating with distinct host chromatin environments.^46–48^ Given our findings implicating class I HDACs in ccc_R08-mediated suppression of HBV transcription, we sought to determine whether ccc_R08’s antiviral activity was accompanied by alterations in HBV-host chromatin associations.

Here, we performed circular chromosome conformation capture analysis (4C-seq) on ccc_R08-treated genotype D HBV-mpPHHs with the HBV genome as the viewpoint. 4C-seq identifies genome-wide interactions between the viral genome and host chromatin by coupling formaldehyde-based freezing of the virus-host association sites followed by restriction enzyme digestion and generation of hybrid junctions between the HBV and human genomes.^49, 50^ Amplification and sequencing of these hybrid DNA fragments allowed us to map the host genomic loci associated with the HBV genome in three-dimensional space. We performed 4C-seq with BglII as the primary restriction enzyme, which covers 73% of the HBV genome and all four promoter elements, as previously reported.^51^ To compare the effects of ccc_R08 with those of an antiviral compound that acts downstream of viral transcription, HBV-mpPHHs were treated every three days for 18 days with either ccc_R08 (20 µM) or the reverse transcriptase inhibitor entecavir (ETV; 10 µM). Genome-wide analysis of two independent replicates of HBV 4C-seq assays revealed that in HBV-mpPHHs, the viral genome is associated with 567 host genomic sites (**Figure 5A**). HBV genomes were associated with sites on human chromosome 19, in line with previously published observations in acutely infected cells,^46, 52^ and were not observed on chromosomes 3, 5, 6, 15 and 20 (**Figure 5A**). ccc_R08-treated cells demonstrated an altered HBV localization profile to 449 sites (**Figure 5A and 5B**). Most notably, the HBV localization to chromosome 19 was lost upon ccc_R08 treatment. ETV-treated cells demonstrated HBV localization to 592 genomic sites (**Figure S7A**). 33% of the HBV-associated genomic regions in untreated cells were shared with those in ccc_R08-treated cells (**Figure 5B**). This suggested that a subset of HBV-host genome interactions is resistant to ccc_R08 treatment while the majority are reconfigured upon drug treatment. On the other hand, 56% of HBV localization sites in untreated cells were shared with ETV-treated samples (**Figure S7B**). This relocalization suggested that nuclear positioning of the HBV genome in HBV-mpPHHs is substantially preserved upon ETV treatment. To determine which of the cellular loci were maintained as HBV-associated sites upon both ccc_R08 and ETV treatment, we intersected these localization sites, identifying 459 host genomic sites that were shared between ccc_R08 and ETV-treated cells.

**Figure 5.**
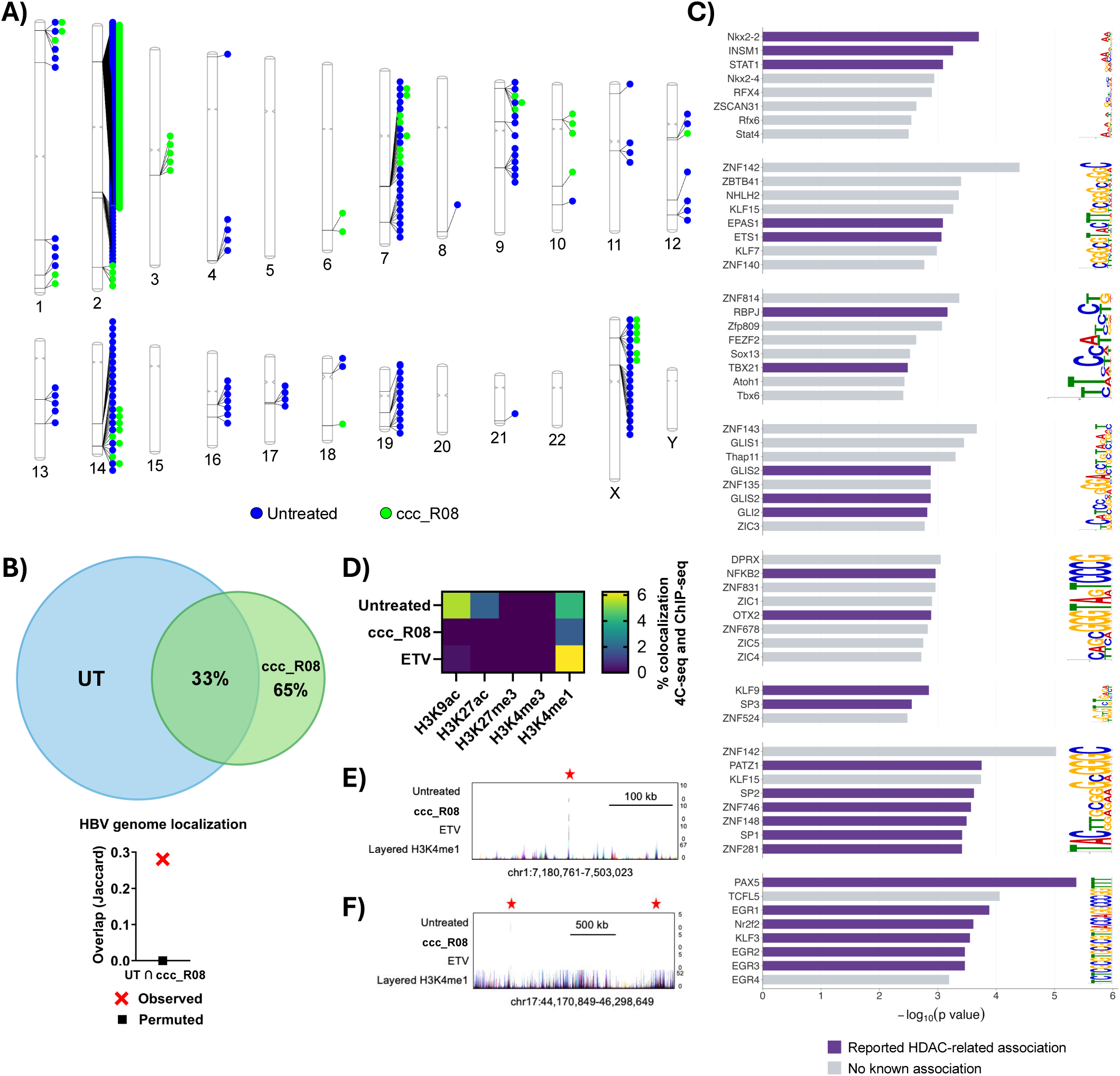
4C-seq analysis reveals ccc_R08 treatment alters the HBV genome host contact landscape in HBV-mpPHHs. **(A)** Position of the HBV-associated host genomic sites throughout the human genome in untreated (blue) and ccc_R08-treated (green) cells. Each circle marks a localization that is shared across two biological replicates at the target genomic region. **(B; top)** Venn diagram of the HBV-associated genomic regions in untreated (UT; blue) compared with ccc_R08-treated (green) cells. The region of common intersection is shown where the two circles overlap, with the percent overlap indicated. **(B; bottom)** The extent of overlap of the regions represented in the Venn diagrams was compared to a “permuted” set of a randomly generated library of locations on the human genome. A value of 0 in the Jaccard analysis designates no overlap and 1 designates perfect overlap. **(C)** Results of the *in silico* analysis using MEME and TOMTOM pipelines of the host sites that are shared between ETV and ccc_R08 treated samples. The enriched motifs are indicated along the right, the transcription factors associated with them indicated along the y-axis with the indicated p value of the association along the x-axis. Blue bars represent transcription factors associated with HDACs in published literature. **(D)** Intersection analysis of the 4C-seq peaks with published chromatin profiling data previously identified by ChIP-seq in hepatoma cells. Data is represented as percent of regions that are shared between HBV-genome associations and host chromatin marks. **(E,F)** UCSC genome browser tracks showing representative HBV localization sites in the different inhibitor treatment conditions compared with layered H3K4me1 in multiple ENCODE tissue types. The HBV-associated peaks are indicated by red stars on (E) chromosome 1 and (F) chromosome 17. The y axis is represented by reads per million reads.

Notably, the number of shared genomic intervals between ccc_R08 and ETV-treated samples exceeded the number of peaks initially identified in the ccc_R08-treated condition. This reflects differences in localization architecture between the datasets, whereby broader HBV-associated peaks in ccc_R08-treated cells overlapped with multiple discrete peaks in the presence of ETV, resulting in an increased number of intervals following intersection.

Given the distinct effects of ccc_R08 and ETV on HBV nuclear localization, we sought to determine whether the genomic loci shared between the two treatment conditions possessed common regulatory features that could provide insight into the host factors involved in HBV–host chromatin associations. *In silico* analysis of these shared genomic loci revealed enrichment for 8 binding elements (**Figure 5C**). These consensus binding motifs were most closely associated with key cellular transcription factors, including STAT, SP, ZNF, and EGR family proteins. Notably, several transcription factors within this subset, including STAT1, ETS1, SP1, and RBPJ, have previously been shown to associate with class I HDACs, either directly or through multiprotein regulatory complexes.^53–56^ The close relationship between HBV-associated genomic sites and HDAC-linked transcription factors led us to assess how these localization sites were compartmentalized according to host chromatin marks. Comparison of the HBV-associated peaks with published histone marks in hepatoma cells revealed that HBV colocalized with active chromatin marks such as H3K9ac and H3K27ac only in untreated cells (**Figure 5D**). This suggested that both ccc_R08 and ETV treatments led to relocalization of HBV genomes away from active chromatin domains. Most strikingly, comparison of the HBV-localization sites with the enhancer chromatin mark H3K4me1 showed increased HBV localization to host enhancer elements in ETV-treated cells (**Figure 5D**). Comparison of the HBV localization sites on chromosome 1 revealed that ETV-treated cells demonstrated an enrichment of HBV tethering at the cellular enhancer element (**Figure 5E**). In contrast, HBV localization to sites on chromosome 17 was lost upon ETV and ccc_R08 treatment (**Figure 5F**). Taken together, these findings suggest that ccc_R08 and ETV differentially alter HBV-host chromatin associations despite sharing certain effects on the chromatin environments associated with the viral genome. Moreover, the relocalization of HBV away from active chromatin domains following ccc_R08 treatment may explain the compound’s ability to suppress viral transcription.

## DISCUSSION

Our work identifies class I HDACs as key host factors underlying the antiviral effects of ccc_R08, a small molecule originally described as a destabilizer of HBV cccDNA.^20^ By combining thermal proteomic profiling of HBV-infected primary human hepatocytes with genetic perturbation, pharmacological inhibition, and analyses of viral-host chromatin contacts, we identified consistent functional associations between ccc_R08 activity and HDAC3, as well as a broader requirement for class I HDACs. Importantly, across different infection models, ccc_R08 reduced viral antigen production without a corresponding measurable decrease in HBV DNA species, including cccDNA (**Figures 3 and S4**). These observations shifted the mechanistic emphasis from viral episome depletion toward host-dependent regulation of cccDNA transcription. The accompanying changes in HBV–host chromatin contacts following ccc_R08 treatment further suggest that the compound acts in the background of broad nuclear or chromatin reorganization (**Figure 5**). Together, these findings not only advance our understanding of the host factors involved in the maintenance and transcriptional regulation of cccDNA but also provide mechanistic insights that may inform the development of more potent analogues, addressing a critical unmet need in the pursuit of an HBV cure.

Our proteomic screening strategy offers a novel perspective on ccc_R08’s mechanism of action by interrogating compound-induced changes at the protein level in a physiologically relevant primary cell setting. While unbiased approaches such as transcriptomic profiling are valuable for identifying cellular pathways affected by compound treatment, they predominantly capture downstream consequences rather than the molecular interactions that initiate these responses. Moreover, host factors that mediate the effects of a compound may not exhibit changes in their transcriptional expression, limiting their identification through such approaches. In contrast, PISA enables the proteome-wide identification of proteins whose thermal solubility changes following compound exposure, providing insight into potential direct drug-protein interactions as well as indirect effects arising from changes in multi-protein complexes.^23, 24^ This approach therefore offers an opportunity to identify host factors more proximal to the mechanism of action of ccc_R08 that may otherwise remain undetected through conventional expression-based profiling.

The identification of HDAC3 as a responsive protein in both HBV-mpPHHs with long-established *in vivo* infection and *de novo* HBV-infected mpPHHs is particularly noteworthy. Despite differences in infection history and potentially in the transcriptional and epigenetic states of the viral episome, our independent screens converged on a common host factor involved in chromatin regulation (**Figure 1**). Subsequent arrayed CRISPR screening provided complementary functional evidence, identifying HDAC3 among several host factors whose disruption diminished cellular responsiveness to ccc_R08 (**Figure 2**). The identification of additional candidates, including PHF5A, ADNP, and HNF4A, suggests that the antiviral effects of ccc_R08 involve a broader network of transcriptional, chromatin-associated, and RNA-processing regulators. The potential involvement of multiple host regulatory factors is consistent with previous transcriptomic studies demonstrating that ccc_R08 elicited a broad host response as early as 3 hours post-treatment, preceding detectable suppression of HBV replication.^20^ Nevertheless, our findings do not establish HDAC3 as a direct molecular target of ccc_R08, and the contributions of these additional host factors to its mechanism of action warrant further investigation.

A key finding of our study was that ccc_R08 can suppress viral gene expression without a detectable reduction in the established cccDNA reservoir. In multiple infection models, antigen suppression was not accompanied by a depletion of intracellular HBV DNA species (**Figures 3 and S4**). To interrogate an established episomal pool more directly, we used doxycycline cycling in HepDE19 cells, where HBeAg production depends on transcripts derived from newly formed cccDNA rather than from the integrated viral construct controlled by a Tet-off promoter.^17^ Furthermore, reintroduction of doxycycline suppresses transcription from the integrated viral genome, rendering cccDNA the predominant source of 3.5-kb HBV RNA. Under these conditions, ccc_R08 significantly reduced both HBeAg secretion and total 3.5-kb HBV RNA levels without a corresponding reduction in cccDNA abundance, supporting a mechanism involving suppression of cccDNA transcription rather than cccDNA degradation (**Figure 3**).

These observations contrast with the original characterization of ccc_R08, which reported reductions in cccDNA abundance in *de novo* HBV-infected primary human hepatocytes and in cccDNA-like molecules in the HBVcircle mouse model.^20^ However, these findings are not necessarily mutually exclusive and may reflect differences in the infection dynamics and experimental systems. Treatment during the early stages of a *de novo* infection may influence cccDNA formation, replenishment, and turnover, whereas the predominant effect of ccc_R08 on an established cccDNA reservoir may be transcriptional repression. Additional factors, including donor variability, viral genotype, and differences in cccDNA quantification methodologies, may also contribute to the observed discrepancies. Although our findings do not exclude the possibility that prolonged transcriptional repression could ultimately influence cccDNA stability, they demonstrate that measurable depletion of cccDNA is not a prerequisite for ccc_R08-mediated suppression of viral transcription. Further studies examining the kinetics of cccDNA turnover and the effects of ccc_R08 on rcDNA-to-cccDNA conversion will be important for determining whether its effects on cccDNA transcription and abundance represent distinct or interconnected mechanisms.

The involvement of class I HDACs in ccc_R08-mediated suppression of viral gene expression is consistent with the established role of these enzymes in the epigenetic regulation of cccDNA transcription (**Figures 3 and 4**). cccDNA is organized as a chromatinized minichromosome, and the acetylation state of cccDNA-bound histones influences its transcriptional state. Early studies showed that increased histone H3/H4 acetylation correlates with active HBV transcription, whereas HDAC1 recruitment and histone hypoacetylation are associated with reduced viral activity.^45^ Interferon-α can suppress viral transcripts while inducing changes in cccDNA-associated chromatin, including histone hypoacetylation and recruitment of transcriptional corepressors.^14, 57^ Moreover, HDAC3 has been implicated in removing histone H4 lysine 8 2-hydroxyisobutyrylation from the cccDNA minichromosome during interferon-mediated repression.^30^ The long noncoding RNA HOXA-AS2 has also been shown to recruit an MTA1–HDAC1/2 complex to cccDNA, reducing cccDNA-associated H3K9ac and H3K27ac and suppressing HBV transcription.^44^ Collectively, these observations underscore the importance of class I HDACs in the transcriptional regulation of cccDNA and, together with our findings, suggest that ccc_R08 may engage with these host factors to suppress viral gene expression.

Given the overlapping regulatory functions of class I HDACs, a particularly interesting observation was the discrepancy between pharmacological inhibition and genetic silencing of HDAC3. While pharmacological inhibition of HDAC3 reduced ccc_R08-mediated suppression of viral antigen and viral transcripts, siRNA-mediated silencing of HDAC3 alone failed to reproduce this phenotype (**Figures 3 and 4**). Previous studies have shown that members of the class I HDAC family exhibit redundant functions and simultaneous depletion of multiple isoforms can produce stronger phenotypes.^41–43^ Consistent with these observations, we found that simultaneous silencing of HDAC1/2/3 or all four class I HDACs rescued ccc_R08-mediated suppression of both viral antigen and RNA, whereas silencing individual isoforms had weaker or no effects (**Figure 4**). These findings suggest that overlapping regulatory functions among class I HDACs may compensate for the loss of individual isoforms, thereby preserving cellular processes required for ccc_R08 activity. This interpretation may also help reconcile our genetic and pharmacological findings, as we cannot exclude the possibility that HDAC3-IN-T247 affected additional class I HDACs at the concentration used.

While our findings support a functional dependence of ccc_R08 on class I HDACs, the precise contribution of these enzymes to the compound’s antiviral mechanism remains unclear. Beyond their catalytic functions, class I HDACs serve as integral components of multiprotein transcriptional regulatory complexes. HDAC3, for example, associates with the nuclear receptor corepressors NCOR1 and SMRT, and studies in mammalian liver have demonstrated that HDAC3 can regulate transcription independently of its deacetylase activity.^58–60^ It is therefore possible that ccc_R08 relies on the enzymatic activity of class I HDACs to modify cccDNA-associated histones or, alternatively, on the structural and regulatory functions of HDAC-containing complexes to establish a transcriptionally repressive environment. Given the broad host transcriptional response previously reported following ccc_R08 treatment,^20^ these complexes may also contribute indirectly to viral suppression through the regulation of host gene expression. Further investigations into the recruitment of class I HDACs to cccDNA, alterations in cccDNA-associated histone modifications, and the contribution of HDAC catalytic activity will help define the molecular basis of ccc_R08-mediated transcriptional repression.

In addition to suppressing viral transcription, ccc_R08 treatment resulted in substantial alterations in the HBV–host chromatin contact landscape, as revealed by our 4C-seq analyses (**Figure 5**). Given our observations that ccc_R08 can suppress viral gene expression without detectable cccDNA depletion, these findings raise the possibility that the compound alters viral–host chromatin associations independently of its effects on episomal abundance. Of particular interest is the comparison between ccc_R08 and ETV, two compounds that suppress HBV through distinct mechanisms. The more extensive alterations in HBV–host chromatin associations observed following ccc_R08 treatment may reflect its effects on viral transcription, a process closely linked to the spatial organization of cccDNA, whereas ETV acts downstream by inhibiting reverse transcription. Nevertheless, the alterations observed following ETV treatment suggest that the spatial organization of viral episomes may also be influenced by changes in viral replication dynamics beyond their transcriptional activity. It will be important to determine whether changes in the spatial organization of cccDNA contribute to ccc_R08-mediated transcriptional repression or arise because of viral silencing.

Interestingly, motif analysis of HBV-associated host genomic regions shared between ETV and ccc_R08 treatment conditions identified binding motifs for several transcription factors previously shown to interact with class I HDACs, providing a potential link between our functional studies and observed changes in HBV–host chromatin associations (**Figure 5C**).

Furthermore, the reduced association of HBV DNA with host genomic regions annotated with transcriptionally active histone marks, including H3K9ac and H3K27ac, following ccc_R08 treatment is consistent with previous observations linking the transcriptional activity of cccDNA to its surrounding chromatin environment (**Figure 5D**).^46, 47^ The importance of nuclear compartmentalization in regulating cccDNA transcription is further exemplified by the SLF2–SMC5/6-mediated recruitment of HBV episomes to promyelocytic leukemia nuclear bodies, resulting in transcriptional repression.^48^ Together with our findings implicating class I HDACs, these observations suggest that ccc_R08 may exploit chromatin regulatory mechanisms to establish a nuclear environment less conducive to viral transcription. Understanding whether class I HDACs contribute to the spatial organization of cccDNA, in addition to regulating the epigenetic state of the viral minichromosome itself, may reveal novel mechanisms through which these host factors regulate HBV gene expression.

From a therapeutic perspective, an important question raised by our findings is whether pharmacological modulation of host chromatin regulatory machinery can establish a state of transcriptional repression that persists beyond the duration of treatment. Previous studies have demonstrated that suppression of HBV gene expression can facilitate the restoration of endogenous host restriction mechanisms, including SMC5/6-mediated repression of cccDNA, although maintaining this repressed state following treatment withdrawal remains a considerable challenge.^61^ It will therefore be important to determine whether the changes in HBV–host chromatin associations induced by ccc_R08 are maintained following compound withdrawal and whether they contribute to sustained viral suppression. Combining small molecules that suppress transcription from established cccDNA with therapeutics that restrict replenishment of the viral reservoir may provide a means of further enhancing the durability of this response.

Several limitations of our study should be considered when interpreting these findings. Although our complementary proteomic and functional genetic approaches identified host factors important for ccc_R08 activity, the molecular target of the compound remains unresolved. In addition, the observed reduction in viral RNA levels is consistent with transcriptional repression, but our measurements of steady-state transcript abundance do not exclude alterations in viral RNA stability. While our 4C-seq analyses provide insight into the nuclear chromatin environments associated with HBV DNA, they do not directly resolve the spatial organization of individual cccDNA molecules or distinguish the contributions of different intracellular HBV DNA species to the observed contact profiles. Our interpretation of these chromatin environments was also informed by publicly available histone modification profiles derived from hepatoma cells. Further characterization of cccDNA and its surrounding chromatin environment in HBV-infected primary human hepatocytes will help establish a mechanistic link between class I HDAC function, nuclear organization, and viral transcriptional repression.

In summary, through an integrated proteomic, genetic, and pharmacological approach, we identified class I HDACs as key host determinants of ccc_R08-mediated suppression of HBV gene expression. Our findings demonstrate that ccc_R08 can suppress viral gene expression without depleting the established cccDNA reservoir and reveal that this suppression is accompanied by substantial alterations in HBV–host chromatin associations. Beyond advancing our understanding of ccc_R08’s mechanism of action, this work highlights the importance of host chromatin regulatory machinery in controlling cccDNA transcription. Further elucidation of the mechanisms through which ccc_R08 engages these cellular processes may not only inform the development of more potent cccDNA modulators but also reveal novel therapeutic opportunities to achieve durable transcriptional silencing of the viral reservoir, an important strategy in the pursuit of an HBV functional cure.

## MATERIALS AND METHODS

### Cells

mpPHHs, genotype A HBV-mpPHHs, and genotype D HBV-mpPHHs were isolated from highly humanized liver chimeric *fah^−/−^ NOD rag1^−/−^ il2rg^null^* (FNRG) mice as previously described.^22, 26, 27^ All mice were housed and bred at The Rockefeller University Comparative Biosciences Center in accordance with NIH guidelines and under IACUC-approved protocols (#18063, #21056, and #24022). All mouse-passaged primary human hepatocytes used in this study were derived from a single donor (Lonza, #HUM4188) to control for variability between experiments. Cells were cultured in Hepatocyte Culture Medium (HCM) (Lonza, #CC-3198) supplemented with 2% DMSO (ATCC, #4-X), 1% gentamicin (Gibco, #15750060), and 0.5% ciprofloxacin (Sigma-Aldrich, #17850-5G-F) with media refreshes every three days.

HepDE19 cells^17^ (kindly provided by Dr. Haitao Guo, University of Pittsburgh) were maintained in Dulbecco’s Modified Eagle Medium (DMEM) (Millipore Sigma, #D6429) supplemented with 10% fetal bovine serum (FBS) (Cytiva, #SH30396.03HI), 1% non-essential amino acids (Thermo Fisher, #11140050), and 1 µg/mL of doxycycline (MedChemExpress, # HY-N0565B). To induce expression from the viral integrant, cells were maintained in DMEM supplemented with 10% FBS and 1% NEAA. Cells seeded for experiments in plate format were cultured in DMEM supplemented with 3% FBS, 1% NEAA, 1% DMSO with or without DOX where indicated. Cells were grown on tissue culture treated surfaces coated with type I bovine collagen (Sigma-Aldrich #C8919, Cell Signaling Technology #04902) according to the manufacturer’s specifications.

HepG2-NTCP and HepG2-NTCP-Cas9 cells were maintained in DMEM supplemented with 10% FBS and 1% NEAA.^62^ Cells used in experiments were cultured in DMEM supplemented with 3% FBS, 1% NEAA, and 2% DMSO. Cells were grown on tissue culture treated surfaces coated with type I bovine collagen (Sigma-Aldrich, #C8919) according to the manufacturer’s specifications.

HEK293-pLentiX cells (Takara Bio, #632180) were cultured in DMEM supplemented with 10% FBS and 1% NEAA. Unless otherwise noted, all tissue culture experiments were maintained at 37°C and 5% CO_2_.

### Virus production and *in vitro* infection

All *in vitro* infection experiments were performed using genotype D HBV produced from HepDE19 cells as previously described.^17, 62^ Briefly, HepDE19 cells were cultured on type I bovine collagen-coated tissue culture surfaces and maintained in DMEM supplemented with 3% FBS, 1% NEAA, and 1 µg/mL DOX. Upon reaching confluency, DOX was withdrawn to induce HBV replication. Beginning 12 days after DOX withdrawal, culture supernatants were collected every three days, centrifuged, and filtered to remove cellular debris. Following a 30-day collection period, supernatants were concentrated using Centricon Plus-70 centrifugal filter devices (MilliporeSigma, #UFC710008), and virus stocks were aliquoted and stored at −80°C.

For infection of HepG2-NTCP and HepG2-NTCP-Cas9 cells, cells were exposed to either virus-free or HBV-containing inoculum at the indicated genome equivalents per cell (GEQ/cell). GEQ/cell was quantified by TaqMan qPCR described below. Virus stocks were diluted in DMEM supplemented with 5% polyethylene glycol 8000 (PEG 8000) (Sigma-Aldrich, #81268) and 2% DMSO. Cells were spinoculated at 37°C for 1 h at 1,000 × g and subsequently incubated with the inoculum overnight. After 16 h, cells were washed five times with PBS and maintained in DMEM supplemented with 3% FBS, 1% NEAA, and 1% DMSO.

For infection of mpPHHs, cells were exposed to either virus-free or genotype D HBV-containing inoculum at the indicated GEQ/cell as previously described.^62^ Virus stocks were diluted in HCM supplemented with 4.5% PEG 8000 and 2% DMSO. Spinoculation and overnight incubation were performed as described above. After 16 h, cells were washed five times with Williams’ E Medium (Gibco, #12551032) and maintained in HCM supplemented with 2% DMSO.

### Lentiviral transduction of arrayed screen

Lentiviral transfer plasmids, each encoding up to four distinct sgRNAs targeting the same gene, were obtained from an established genome-wide arrayed human gene ablation library^38^ kindly provided by Dr. Adriano Aguzzi. Gene-specific lentiviral particles were generated using HEK293-pLentiX cells in a 96-well format, with each well corresponding to a single gene target. Briefly, cells were seeded at 30,000 cells/well in type I bovine collagen-coated 96-well plates in DMEM supplemented with 10% FBS and 1% NEAA. After 16 h, gene-specific plasmids (350 ng) were co-transfected with the second-generation packaging plasmid psPAX2 (262.5 ng; Addgene #12260) and envelope plasmid pMD2.G (87.5 ng; Addgene #12259) using 1.4 µL of FuGENE HD transfection reagent (Promega, #E2311) in 61.4 µL of Opti-MEM (Gibco, #31-985-070). Transfection mixtures were incubated for 30 min at room temperature (RT) before addition to the cells. At 6 h post-transfection, the medium was replaced with fresh DMEM supplemented with 3% FBS and 1% NEAA. Lentiviral supernatants were harvested 72 h post-transfection, diluted 1:1 in DMEM supplemented with 3% FBS, 1% NEAA, and 8 µg/mL polybrene (Millipore Sigma, #TR-1003-G), and stored at −80°C.

For transduction, HepG2-NTCP-Cas9 cells were seeded at 5,000 cells/well in type I bovine collagen-coated 96-well plates in DMEM supplemented with 10% FBS and 1% NEAA. After 16 h, lentiviral supernatants were diluted 1:5 in DMEM supplemented with 3% FBS, 1% NEAA, and 4 µg/mL polybrene and added to the cells. Cells were spinoculated at 1,000 x g for 1 h at 37 °C and subsequently incubated overnight. At 24 h post-transduction, the medium was replaced with fresh DMEM supplemented with 3% FBS and 1% NEAA.

### Small molecule reagents

ccc_R08 (MedChemExpress, #HY-148560), HDAC3-IN-T247 (MedChemExpress, #HY-123295), and entecavir (MedChemExpress, #HY-13623) were obtained as powders, dissolved in DMSO according to the manufacturer’s instructions, and stored at −80°C as single-use aliquots.

### Immunofluorescence imaging

Cells were fixed with 4% paraformaldehyde (Thermo Fisher, #AA473929M) for 15 min at RT, washed twice with PBS, and permeabilized with 0.1% Triton X-100 (IBI Scientific, #IB07100) for 10 min at RT. Following two washes with PBS, cells were blocked with 5% goat serum (Jackson ImmunoResearch, #005-000-121) in PBS for 1 h and subsequently incubated overnight at 4°C with an anti-HBcAg primary antibody (Millipore Sigma, #216A-16-ASR) diluted 1:1,000 in blocking solution. The following day, cells were washed twice with PBS containing 0.1% Tween-20 (PBS-T; Promega, #H5151) and incubated for 1 h at RT with an Alexa Fluor 594-conjugated goat anti-rabbit secondary antibody (Invitrogen, #A-11012) and Hoechst nuclear stain (Thermo Fisher, #H1399), both diluted 1:5,000 in 5% goat serum in PBS-T. Cells were washed three times with PBS-T and once with PBS before imaging using the BioTek Cytation 7 Cell Imaging Multimode Reader (Agilent). Image analysis was performed using Gen5 software (Agilent).

### Chemiluminescence immunoassay

HBeAg and HBsAg levels in culture supernatants were quantified using chemiluminescent immunoassay kits (DiaSino, #DS187701 and #DS187702) according to the manufacturer’s instructions with 50 µL of supernatant per sample. Luminescence was measured using the GloMax Discover Microplate Reader (Promega).

### Gene knockdown using siRNAs

All siRNA-mediated knockdowns were performed using siGENOME SMARTpool siRNAs (Horizon Discovery) targeting *HDAC1* (M-003493-02-0005), *HDAC2* (M-003495-02-0005), HDAC3 (M-003496-02-0005), and HDAC8 (M-003500-02-0005). The siGENOME Non-Targeting siRNA Control Pool #2 (siCTL) (D-001206-14-05) was used as a negative control. Transfections were performed using DharmaFECT 4 transfection reagent (Horizon Discovery, #T-2004-02) at a final concentration of 0.4% (v/v) according to the manufacturer’s instructions. Gene-specific siRNAs were used at a final concentration of 25 nM per target, with siCTL added as needed to maintain a constant total siRNA concentration of 100 nM across all experimental conditions.

### Western blot analysis

Cells were harvested in 500 µL of ice-cold PBS using a cell scraper and pelleted by centrifugation at 1,000 × g for 10 min at 4°C. Following aspiration of the supernatant, cell pellets were resuspended in 100 µL of RIPA Lysis and Extraction Buffer (Thermo Fisher, #89901) supplemented with 1X Halt Protease Inhibitor Cocktail (Thermo Fisher, #78420). Following lysis, cellular debris was removed by centrifugation at 10,000 × g for 10 min at 4°C, and clarified lysates were collected. Protein concentrations were determined using the Pierce BCA Protein Assay Kit (Thermo Fisher, # 23225) according to the manufacturer’s instructions. For each sample, 15 µg of total protein was separated by SDS-PAGE using 4–20% Mini-PROTEAN TGX Precast Protein Gels (Bio-Rad, #4561094) and transferred onto Trans-Blot Turbo Mini 0.2 µm nitrocellulose membranes (Bio-Rad, #1704158) using the Trans-Blot Turbo Transfer System (Bio-Rad). Following transfer, membranes were blocked with 5% (w/v) nonfat dry milk in Tris-buffered saline containing 0.1% Tween-20 (TBS-T) and incubated overnight at 4°C with an anti-HDAC3 primary antibody (Proteintech, #81211-1-RR) diluted 1:5,000. Membranes were subsequently washed three times with TBS-T and incubated for 1 h at RT with an HRP-conjugated secondary antibody (Thermo Fisher, #31460) diluted 1:20,000. Following three additional washes with TBS-T, protein bands were visualized using Immobilon Forte Western HRP Substrate (Millipore, #WBLUF0500) and imaged using the Azure 600 Imaging System (Azure Biosystems) with automatic exposure settings. Due to the similar molecular weights of HDAC3 and β-tubulin, membranes were stripped using Restore Western Blot Stripping Buffer (Thermo Fisher Scientific, #21059), reblocked, and incubated with an HRP-conjugated anti-β-tubulin antibody (Proteintech, #HRP-66240) diluted 1:20,000. Band intensities were quantified by densitometric analysis using Fiji (ImageJ), and HDAC3 protein levels were normalized to β-tubulin.

### Quantitative polymerase chain reaction (qPCR)

For intracellular DNA quantification, cells were harvested in 500 µL of ice-cold PBS using a cell scraper and pelleted by centrifugation at 1,000 × g for 10 min at 4°C. Following aspiration of the supernatant, cell pellets were resuspended in 200 µL of PBS, and total DNA was extracted using the DNeasy Blood & Tissue Kit (Qiagen, #69506) according to the manufacturer’s instructions. Total HBV DNA was quantified by qPCR using TaqMan Universal PCR Master Mix (Thermo Fisher) and the primer–probe set listed in Supplementary Table 1. The TaqMan Copy Number Reference Assay for RNase P (Thermo Fisher, #4403328) was used as an endogenous reference control. Reactions were performed using the QuantStudio 3 Real-Time PCR System (Thermo Fisher) under the following cycling conditions: 50°C for 2 min and 95°C for 10 min, followed by 40 cycles of 95°C for 30 s and 60°C for 1 min. Relative HBV DNA levels were normalized to RNase P and calculated using the 2⁻^ΔΔCt^ method.

For extracellular HBV DNA and viral genome equivalent quantification, DNA was extracted from 300 µL of culture supernatant or 25 µL of concentrated virus stock diluted with 275 µL of PBS using the QIAamp 96 DNA Blood Kit (Qiagen, #51161) according to the manufacturer’s instructions. HBV DNA levels were quantified by TaqMan qPCR as previously described.^63^

### Quantitative reverse transcription PCR (qRT-PCR)

Total RNA was extracted using the RNeasy Mini Kit (Qiagen, #74106) according to the manufacturer’s instructions, including the optional on-column DNase digestion step. RNA concentration and purity were determined using a NanoDrop spectrophotometer (Thermo Fisher). For each sample, 1 µg of total RNA was reverse-transcribed into cDNA using the High-Capacity cDNA Reverse Transcription Kit (Applied Biosystems, # 4374967) according to the manufacturer’s instructions, with the initial incubation at 25°C shortened to 2 min. The resulting cDNA was diluted 1:10 and subjected to qPCR using PowerUp SYBR Green Master Mix (Applied Biosystems, # A25742) and the primers listed in Supplementary Table 1. Reactions were performed using the QuantStudio 3 Real-Time PCR System (Thermo Fisher Scientific) under the following cycling conditions: 50°C for 2 min and 95°C for 10 min, followed by 40 cycles of 95°C for 15 s and 60°C for 1 min. Melt curve analysis was performed at 95°C for 15 s and 60°C for 1 min, followed by a gradual increase to 95°C at a ramp rate of 0.1°C/s and a final hold for 15 s. Relative transcript levels were normalized to the reference gene encoding TATA-binding protein (TBP) and calculated using the 2^⁻ΔΔCt^ method.

### cccDNA inversion quantitative PCR (cinqPCR)

To quantify cccDNA, cinqPCR was performed as previously described.^39^ Briefly, intracellular DNA was extracted using the DNeasy Blood & Tissue Kit (Qiagen) as described above. A total of 500 ng of extracted DNA per sample was subjected to restriction digestion in a 20 µL reaction containing 1X CutSmart Buffer, 10 U of HhaI (New England Biolabs [NEB], #R0139L), and 7.5 U of RecJf (NEB, #M0264L). Reactions were incubated for four cycles of 15 min at 37°C and 15 min at 42°C, followed by heat inactivation at 80°C for 20 min. To circularize the resulting DNA fragments, a 10 µL solution containing 500 U of T4 DNA ligase (NEB, # M0202L), 4.5 mM molecular-grade ATP, and 1X CutSmart Buffer was added to each reaction, followed by incubation at 16°C for 2 h and heat inactivation at 80°C for 20 min. Circularized DNA products were subsequently linearized by adding a 5 µL solution containing 10 U of XbaI (NEB, # R0145L) in 1X CutSmart Buffer and incubating at 37°C for 1 h, followed by heat inactivation at 80°C for 20 min.

To quantify the inverted DNA product, 2 µL of each sample was added to a 20 µL ddPCR reaction containing 1X ddPCR Supermix for Probes (Bio-Rad, #1863027), 150 nM of the primer–probe set targeting either cccDNA or total HBV DNA (Supplementary Table 1), and 1X TaqMan Copy Number Reference Assay for RNase P. Droplets were generated using the QX200 Droplet Generator (Bio-Rad) according to the manufacturer’s instructions. PCR amplification was performed under the following cycling conditions: 95°C for 10 min, followed by 40 cycles of 95°C for 10 s, 54°C for 15 s, and 68°C for 1 min, with a final incubation at 95°C for 10 min. Droplets were analyzed using the QX200 Droplet Reader (Bio-Rad) with FAM and VIC detection channels, and data were analyzed using QuantaSoft software (Bio-Rad).

### Cell viability assay

Cell viability was assessed using the PrestoBlue High Sensitivity (HS) Cell Viability Reagent (Thermo Fisher Scientific) according to the manufacturer’s instructions. Cells were incubated with 1X PrestoBlue HS reagent for 30 min at 37 °C, after which the supernatants were transferred to a black-walled, clear, flat-bottom microplate (Corning). Fluorescence was measured at excitation and emission wavelengths of 560 and 590 nm, respectively, using the BioTek Cytation 7 Cell Imaging Multimode Reader (Agilent).

### PISA assay

Cells were harvested, washed twice with PBS, and resuspended in PBS supplemented with a protease inhibitor cocktail (Roche). Cell suspensions were carefully aliquoted into PCR tubes, ensuring that the liquid was collected at the bottom of each tube and that no visible air bubbles remained. Samples were heated for 3 min at the indicated temperatures (48–59 °C, 10 steps), followed by incubation at room temperature for 4 min, and subsequently snap-frozen on dry ice. Samples were stored at -80 °C.

### Sample preparation for mass spectrometry

Samples were pooled into Protein LoBind tubes (Eppendorf). Cells were lysed in 0.4% NP-40/IGEPAL by subjecting the samples to three freeze–thaw cycles. Lysates were centrifuged at 20,000 × g for 20 min at 4 °C, and the resulting supernatants were transferred to fresh Protein LoBind tubes. Protein concentrations were determined using the bicinchoninic acid (BCA) assay according to the manufacturer’s instructions (Thermo Fisher). 20 µg of protein from each sample were adjusted to a final SDS concentration of 1% and supplemented with 5 mM tris(2-carboxyethyl)phosphine (TCEP). Samples were incubated for 30 min, followed by the addition of chloroacetamide (CAA) to a final concentration of 20 mM. Alkylation was performed for 30 min in the dark. Proteins were subsequently precipitated using methanol/chloroform precipitation. Briefly, four volumes of methanol were added to each sample, followed by vortexing. One volume of chloroform was then added, and samples were vortexed again. Subsequently, three volumes of water were added, resulting in sample turbidity. After vortexing, samples were centrifuged at 20,000 × g for 10 min at 4 °C. The upper aqueous phase was carefully removed, and one volume of ice-cold methanol was added to the remaining protein-containing fraction. Samples were gently mixed and centrifuged again at 20,000 × g for 10 min at 4 °C. The supernatant was discarded, and the resulting protein pellets were air-dried in a fume hood. Protein pellets were resuspended in 2 M urea prepared in 50 mM Tris buffer. The urea concentration was subsequently diluted to 1 M, and proteins were digested overnight at 25 °C using a Lys-C/trypsin mixture at an enzyme-to-protein ratio of 1:50. Digestion was terminated by acidification of the samples. For samples analyzed using the nanoElute system, peptides were desalted using C18 StageTips (Thermo Fisher Scientific) according to the manufacturer’s instructions.

### Mass spectrometry

Peptide samples were analyzed using either a nanoElute UPLC system (Bruker Daltonics) or an Evosep One system (Evosep Biosystems), coupled to a timsTOF Pro 2 mass spectrometer (Bruker Daltonics). For both LC-systems, peptides were separated using a 15 cm Aurora Elite CSI C18 column (IonOpticks). Chromatographic separation was performed using either a custom gradient at a flow rate of 400 nL/min or the predefined 40 samples-per-day (SPD) Whisper gradient. For the custom gradient, the proportion of Buffer B (0.1% formic acid in acetonitrile) was increased from 2% to 20% over 32 min, followed by an increase to 28% at 35 min and 85% at 37 min. The latter condition was maintained for 3 min. The mass spectrometer was operated in positive ionization mode using data-independent acquisition with parallel accumulation–serial fragmentation (diaPASEF). DIA isolation windows were optimized according to the expected precursor ion density using pyDIA.^64^ Each acquisition cycle consisted of one full MS scan followed by 12 PASEF MS/MS scans, combining four ion mobility windows.

### Mass spectrometry data processing and analysis

Raw mass spectrometry data were processed using Spectronaut v18^65^ in library-free mode (directDIA). Database searches were performed against the UniProt Homo sapiens reference proteome (UP000005640; 20,375 entries) and a hepatitis B virus (HBV) protein database (7 entries). Carbamidomethylation of cysteine residues was specified as a fixed modification, whereas protein N-terminal acetylation and methionine oxidation were specified as variable modifications. All remaining search parameters were maintained at their default settings. All subsequent data processing and statistical analyses were performed in R. For global proteomics analyses, proteins quantified in two out of the three replicates in at least one experimental condition were retained. Intensities were normalized by median centering and log2 transformation. Missing values were imputed using k-nearest neighbor (k-NN) imputation for missing-at-random values and downshifted normal distribution sampling for missing-not-at-random values.^66^ Fold changes were calculated relative to the corresponding vehicle-treated samples. Statistical comparisons were performed using two-tailed Student’s t-tests.

### 4C-seq (Circular Chromosome Conformation Capture Assays)

4C-seq was performed in 600,000 cells with BglII as the primary restriction enzyme to digest the genomic DNA in HBV-infected hepatocytes. The BglII site was selected as a viewpoint on the HBV core promoter region located at nucleotide position 1983 in HBV genotype D. Samples were crosslinked in 1% formaldehyde for 10 min at room temperature before being quenched in 0.125 M glycine for 5 min on ice. The cells were lysed in NP-40 containing lysis buffer for 10 min on ice before resuspending the nuclei in Restriction Enzyme Buffer 3.1 (NEB). The nuclei were permeabilized in 0.3% SDS for 1 h on a shaker at 37 °C, following which the SDS was sequestered using 2% Triton X-100. The nuclei were digested with 400 U of BglII overnight on the 37 °C shaker, and a further 300 U of BglII the following day for 4 h. The restriction enzyme was inactivated at 65 °C for 20 min in 1% SDS, diluted in 6.125 mL of 1.15X T4 DNA Ligase Reaction Buffer and sequestered with 1% Triton X-100 for 1 h at 37 °C. Intramolecular ligation reaction was carried out for 4 h in 100 U of T4 DNA Ligase (NEB). Crosslinks were reversed and proteins were digested with Proteinase K (NEB) and heating at 65 °C overnight. RNA was degraded with RNase treatment at 37 °C for 1 h. DNA was purified using phenol:chloroform:isoamyl alcohol treatment followed by precipitation using isopropanol and using a PCR purification kit (Qiagen). The DNA was further digested using the secondary restriction enzyme NlaIII (NEB) at 37 °C overnight. The DNA was purified using phenol:chloroform:isoamyl alcohol followed by isopropanol precipitation. The NlaIII-digested library was diluted in 15 mL of 1X T4 DNA Ligase Reaction buffer and circularization was performed overnight with 100 U of T4 DNA Ligase. The 4C library was purified by phenol:chloroform:isoamyl alcohol, precipitated with isopropanol and resuspended in 100 µL of Buffer EB (Qiagen). Inverse PCRs were performed on these libraries using primers complementary to the HBV genotype D at the viral core promoter region. The DNA amplified by inverse PCRs was diluted 1:100 in TE buffer before being used as templates for nested inverse PCR. The PCR reactions were pooled and purified using the Qiagen PCR Purification kit. Sequencing libraries were generated using the NEB Ultra Kit. Sequencing reactions were spiked with 25% PhiX to increase complexity of the libraries. Twelve samples were pooled per run for sequencing on an Illumina NextSeq sequencing platform (University of Wisconsin Center for Precision Medicine).

### 4C-seq analysis

High-throughput 4C-seq data was aligned to the hg38 reference human genome using the alignment parameters in Minimap2. The aligned data was sorted using SAMtools and genome coverage of the aligned intervals was computed using BEDtools on the Galaxy project server. The independent biological replicates of the 4C-seq samples were intersected using BEDtools. 4C-seq peaks containing reads higher than 100 reads aligned to the human genome were selected for downstream predictive analysis for transcription factor binding. BEDtools was used to identify the 100 base pair sequences on either side of the peaks. These sequences were assessed for conserved sequence motifs between ccc_R08 and ETV-treated conditions using MEME and their associated transcription factor binding elements using TOMTOM. The statistical significance of the 4C-seq localization sites during the different treatment conditions was calculated using the Jaccard analysis tool on BEDtools. The “observed” values were calculated using intersection of the untreated samples with that of the treated samples. This was compared with “permuted” values where the HBV localization sites were intersected with a set of randomly generated genome localization sites of the same size and numbered as HBV-associated regions.

## Data analysis and availability

Unless otherwise indicated, all experiments were performed at least three independent times with a minimum of three technical replicates per condition. Figure legends specify whether individual data points represent individual replicates or mean values. Statistical analyses were performed using GraphPad Prism 10 (GraphPad Software), and figures were prepared using R and the ggplot2 package. OpenAI Codex was used to assist in the development and refinement of R scripts for figure preparation, including plot styling, panel layout, and file export.

The mass spectrometry proteomics data have been deposited to the ProteomeXchange Consortium via the PRIDE^67^ partner repository with the dataset identifier PXD088546. High-throughput sequencing data have been submitted to the NCBI’s Gene Expression Omnibus (GEO) repository and are available under the accession number GSE358860.

## Acknowledgements

We thank the members of the Rice Laboratory at Rockefeller University, de Jong Laboratory at Weill Cornell Medicine, and Michailidis Laboratory at Emory University for the valuable insights, discussions, and materials used throughout this project. We also appreciate and thank the Guo Laboratory at the University of Pittsburgh for generously providing the HepDE19 cell line used in this study. This work was supported in part by the National Institutes of Health (NIH) through R01 awards AI190067 and AI181682, DP1 awards DK139804 and DA066168 to E.M.; NIGMS T32 Institutional Training Grant GM152344 to A.J.; and NIGMS R35 Maximizing Investigators’ Research Award (MIRA) GM154938 to K.M.

## Contributions

A.J., C.M.B., D.E.G., K.M., and E.M. conceptualized this study. A.J., M.S., C.M.B., G.J.M., G.D., Ev.M., J.N.C., K.C.L., C.Z., Y.Z., Y.P.J., and K.M. performed the experiments. A.J., M.S., C.M.B., G.J.M., G.D., K.M., and E.M. performed the analysis. A.A., Y.P.J., D.E.G., K.M., and E.M. supervised the research. A.J., M.S., C.M.B., G.J.M., and K.M. drafted the original manuscript and figures. All authors reviewed and approved the final version of the manuscript.

## SUPPLEMENTARY MATERIALS

**Supplementary Table 1:** Primer sequences and other materials

**Supplementary Figure 1:** PISA profiling of in vivo HBV-infected mpPHHs

**Supplementary Figure 2:** PISA profiling of de novo HBV-infected mpPHHs

**Supplementary Figure 3:** Arrayed CRISPR knockout screen of candidate host factors

**Supplementary Figure 4:** Antiviral activity of ccc_R08 across HBV infection models

**Supplementary Figure 5:** Effect of HDAC3 silencing on ccc_R08 activity in HepDE19 cells

**Supplementary Figure 6:** Viral antigen and transcript levels following class I HDAC silencing

**Supplementary Figure 7:** HBV–host chromatin contacts following entecavir treatment

## Notes

### Competing Interest Statement

The authors have declared no competing interest.

